# Knockdown of neuronal methylenetetrahydrofolate reductase increases mortality and phagocytosis and impacts climbing behavior and RNA transcription levels after exposure to hypoxia using a *Drosophila melanogaster* model

**DOI:** 10.64898/2026.12.01.770519

**Authors:** Alek J. Abell, Ava L. Ibata, Nora Jones, Kalysta Conley, Amber Juba, Lori M. Buhlman, Nafisa M. Jadavji

## Abstract

**Background/Objectives:** Hypoxia is a clinically relevant stressor implicated in stroke, cancer, chronic lung disease, dementia, and other disorders of impaired tissue perfusion. Nutrition shapes hypoxia responses and aging by modulating oxygen sensing, mitochondrial function, oxidative stress, and cellular repair. One-carbon metabolism, centered on vitamin B9, links dietary nutrients to cellular adaptation and survival following hypoxia. However, the interaction between hypoxia and vitamin B9 metabolism, mediated by methylenetetrahydrofolate reductase (MTHFR), remains poorly understood. This study therefore investigated hypoxia in a Drosophila melanogaster model with reduced neuronal MTHFR expression.

**Methods:** Flies with neuronal RNAi knockdown of CG7560 (MTHFR equivalent) were exposed to hypoxia. Mortality, climbing behavior, apoptosis, and phagocytosis were assessed 24 hours and 7 days post-hypoxia, and RNA sequencing was performed on head tissue at 24 hours.

**Results:** Hypoxia-exposed knockdown flies showed increased mortality at 24 hours. Climbing assays revealed reduced motivation persisting through seven days and fewer movements at 24 hours. Brain tissue showed reduced active caspase-3-positive volume in hypoxia-exposed knockdown flies, and female knockdown flies exhibited more Draper 5D14-positive cells after hypoxia than controls. RNA sequencing identified sex as the dominant driver of transcriptional variation (187 differentially expressed genes), followed by genotype (120 genes), with oxygen level contributing modestly (10 genes).

**Conclusions:** Reduced neuronal MTHFR expression modulates the organismal response to hypoxia in a sex-dependent manner in *Drosophila melanogaster*. To our knowledge, this is the first characterization of this response in a CG7560 (RNAi) model.

## 1. Introduction

A common feature underlying many age-related diseases is tissue hypoxia, a condition characterized by inadequate oxygen availability relative to metabolic demand. Hypoxia occurs during acute events such as ischemic stroke and traumatic injury, as well as in chronic conditions including chronic obstructive pulmonary disease, sleep apnea, cardiovascular disease, cancer, and neurodegenerative disorders [1]. Aging itself is associated with progressive declines in vascular function, mitochondrial efficiency, and metabolic resilience, all of which increase susceptibility to hypoxic injury [2].

Nutritional status is a critical but often overlooked determinant of resilience to hypoxic stress. Emerging evidence demonstrates that nutrient availability influences oxygen sensing pathways, mitochondrial function, oxidative stress responses, and cellular repair mechanisms [3–5]. Among nutritional pathways, one-carbon (1C) metabolism is particularly important because it integrates dietary nutrients with fundamental processes required for cellular adaptation and survival including regulation of cell proliferation, stress resistance, embryonic stem cell (ESC) functions, and embryo development[6]. These functions are accomplished through nucleotide synthesis, redox homeostasis, methylation reactions, and energy metabolism, all of which are essential for maintaining cellular function during periods of physiological stress [7]. Vitamin B9 (folic acid) is a central component of the 1C metabolic network. Through these mechanisms, 1C metabolism regulates epigenetic programming and gene expression, thereby influencing cellular responses to environmental stressors, including hypoxia.

Methylenetetrahydrofolate reductase (MTHFR) is a 1C enzyme involved in breaking down vitamin B9 into usable forms. Up to 15% of North Americans and Europeans have a polymorphism in the *Mthfr* gene [8] which results in reduced levels of enzyme, elevated levels of plasma homocysteine, as well as increased susceptibility to several neurological diseases [9]. Despite growing recognition of the importance of nutrition in healthy aging, significant gaps remain in our understanding of how 1C metabolism influences biological responses to hypoxia. The aim of this study was to investigate the impact of hypoxia combined with neuronal knockdown of MTHFR (*CG7560)* using the *Drosophila melanogaster* model. The fruit fly model is a powerful and cost-effective model for studying hypoxia-related mechanisms due to its genetic tractability, short life cycle, and extensive conservation of biological pathways with humans.

## 2. Materials and Methods

### 2.1 *Drosophila melanogaster* model and experimental manipulations

We obtained *w^1118^* female and male flies (Bloomington Drosophila Stock Center, Indiana University, Bloomington, IN, USA) and MTHFR (*CG7560)* RNAi flies from the Drosophila Research and Screening Center-Biomedical Technology Research Resource at Harvard Medical School [10]. The *MTHFR* (*CG7560)* RNAi fly was backcrossed onto *w^1118^* background and then crossed with neuronal *elav-GAL4.* The full genotype of the flies used in this study are the following, for *CG7560 (*RNAi) +*w¹¹¹⁸*; UAS-*CG7560*-RNAi/+; *elav*-GAL4/+ (“*+w^1118^*” indicates chromosomes crossed in from the control *w^1118^* flies) and the control fly is*: w^1118^*; *+w^1118^*; *+w^1118^*. The flies were housed in a controlled laboratory environment, 25°C with consistent 12-hour light-dark cycles.

Our experimental manipulations are summarized in **Figure 1**. At about 5-6 days post-eclosion, adult flies are either subjected to hypoxia for a period of 2 hours or left in atmospheric oxygen levels (normoxia). Twenty-four hours after the exposure to hypoxia, the flies were subjected to one of the following experiments: mortality, climbing assay, larvae escape time, or brains tissue dissection for immunofluorescence staining or whole head RNA sequencing.

**Figure 1.**
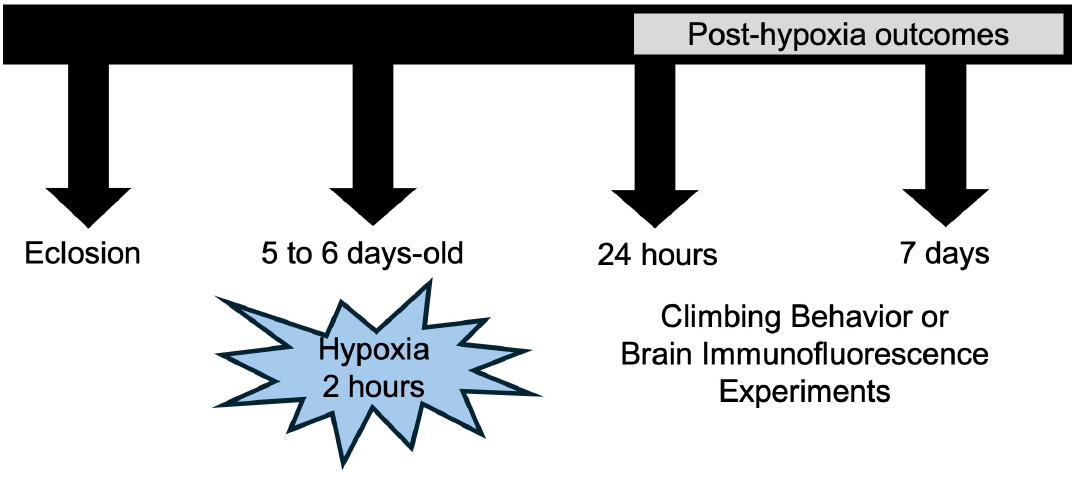
Experimental timeline of experiments. Offspring from female and male RNAi and *w^1118^ Drosophila melanogaster* were exposed to 2 hours of hypoxia at 1% oxygen or normoxia conditions. After which all flies were maintained in normoxia conditions for 24 hours prior to health outcome measurements. These measurements included negative geotaxis (climbing) assays; brain tissue was dissected for immunofluorescence experiments or mortality measurements. Furthermore, larvae underwent escape behavior measurements during hypoxia exposure.

### 2.2 Quantitative real-time RT-PCR

To confirm reduced neuronal expression of *CG7560* RNA was extracted from brain tissue and cDNA synthesis and real-time reactions were performed as outlined previously [11]. Primers for *CG7560 5’-*AAGGCAAAGATTGATGCTGGAGCAG*-3’* and antisense *5’-* CCACAACAATGGGTACCGAGATTCC*-3’)* were designed using Primer 3 software.

### 2.3 Hypoxia Treatment

An Eppendorf CellXpert (C170i) was used to induce hypoxia in flies. Flies 5-6 days post eclosion were subjected to 1% O_2_, 26°C, and 0.1% CO_2_ for 2 hours [12]. After hypoxia exposure, flies were transferred to normoxic (20% O_2_) conditions for 24 hours prior to survival measurements, climbing assay, or immunofluorescence measurements.

### 2.4 Behavioral Escape Response of Larvae to Hypoxia

To confirm exposure to hypoxia, we performed larvae climbing experiments [13–15]. These experiments were performed in the hypoxia chamber, using the transparent cover to count larvae that moved out of food vial. Vials containing larvae at all stages were placed in the hypoxia chamber, along with flashlights to illuminate the interior of the chamber. The chamber was activated and allowed to reach the desired point of hypoxia. At that stage, the number of larvae in each of the 7 to 8 vials per condition group that exhibit a behavioral escape response was recorded at time 0, 5, and 10 minutes. We measured larvae from *w^1118^* and *MTHFR* (*CG7560)* RNAi groups as well as flies under normoxia and hypoxia conditions.

### 2.5 Mortality Levels

Starting 24 hours after hypoxia exposure, daily mortality was recorded (n = 100 individual flies over 5 vials). These flies were separate by sex and recorded daily mortality for 30 days. Approximately 150 flies over 7 vials were used for this assay.

### 2.6 Climbing Assay

We measured climbing behavior (negative geotaxis) in flies [16] at 24 hours and 7 days after exposure to hypoxia. Flies from each experimental group were placed individually into one of 16 transparent 5 mm diameter, 80 mm long polycarbonate tubes. The MB5 Multibeam Activity Monitor (Trikinetics Inc. Waltam, MA, USA) holds the tubes in a vertical position with 9 infrared beams passing through each at 3 mm vertical distances for a total of 51 mm, leading to a total of 17 unique positions in the tube. The Multi-Beam Monitor (MBM) device records the position of the fly in the tube each second for 20 minutes, counting a movement as any positional change that was captured per second through singular or multiple beam breaks. To determine climbing motivation, a “climbing attempt” was recorded every time the fly ascended to a peak and reversed travel for a minimum of 3 mm. The total upward movement is determined by counting the number of beam breaks as a fly ascends. Individual fly behavior was measured for 10 to 12 flies per experimental group.

### 2.7 Immunofluorescence

Brain tissue from 9 to 12 flies was used for immunofluorescence analysis to assess molecular mechanisms involved hypoxia and increased dietary intake of FA. Brain tissue was fixed with using 3.7% formaldehyde and then blocked using normal goat serum (NGS, 1:10) diluted in PBS-T. The active caspase-3 primary antibody (ac3; 1:100, Cell Signaling Technologies, Danvers, MA, USA, RRID: AB_331439) and DRAPER 5D14 (Developmental Studies Hybridoma Bank, University of Iowa, IA, USA, Catalog: #RRID: AB_2618105) were diluted in phosphate buffered saline (PBS-T) and incubated with brain tissue overnight at 4°C. The next day, whole brains were incubated in an anti-rabbit Alexa Fluor 488 OR 555-conjugated secondary antibody (1:200, Cell Signaling Technologies Danvers, MA, USA, Catalog: 4408S (488); 4413S (555)) and then mounted for microscope analysis. Z-stacks of active caspase-3 and DRAPER 5D14 per brain were captured at 200X magnification with Revolve ECHO microscope and images were collected for automated 3D analysis using ImageJ, surface area, volume and number of cells were quantified [17]. All microscope procedures were conducted by individuals blinded to experimental groups.

### 2.8 Statistics

Using GraphPad Prism 11 we performed the D’Agostino-Pearson normality test prior to ANOVA testing. Relative gene expression was analyzed using un-paired t-test. The larvae escape time was analyzed using two-way ANOVA with repeated measures. Climbing attempts and movement in flies at 24 hours and 7 days post-hypoxia were analyzed using a three-way ANOVA and significant main effects were followed up with Tukey’s multiple comparisons test. Immunofluorescence data was quantified using a two-way ANOVA via GraphPad Prism 11. The mean and the standard error of the mean of each group is presented on the graphs unless otherwise indicated.

### 2.9. RNA sequencing experiments

Twenty-four hours post-hypoxia multiple fly head tissue was removed and snap frozen using dry ice. Samples were collected from female and male RNAi and *w^1118^* flies. Approximately 20mg of tissue was collected and three replicates were collected. RNA preparation, library preparation, and sequencing, was completed by GENEWIZ® NGS Services from Azenta Life Sciences (South Plainfield, NJ, USA).

#### 2.9.1. RNA Isolation, Sequencing

Total RNA was extracted with Qiagen RNeasy Plus Universal Mini kit using the manufacturer’s instructions. RNA quantification was completed with a Qubit 4.0 Fluorometer, and RNA integrity was verified with TapeStation. RNA-seq libraries were prepared using the NEBNext Ultra II RNA Library Prep Kit for Illumina and Poly(A) mRNA Magnetic Isolation Module according to manufacturer recommendations. The mRNA was enriched using Oligo(T) beads, fragmented, and converted to cDNA. Sequencing adapters and sample-specific indices were added, followed by limited cycles of PCR. Prior to sequence alignment, files were assessed for quantity and quality.

Sequencing libraries were clustered and multiplexed on the Illumina NovaSeq instrument based on the manufacturer’s instructions. A 2×150 bp paired-end configuration was used for sequencing the samples. The files generated from Illumina NovaSeq raw sequence data were converted into FASTQ files.

The raw data files were processed using FASTQC and Trimmomatic v.0.36 [18]. To remove possible adapter sequences and poor-quality nucleotides. Trimmed reads were mapped to the *Drosophila melanogaster* reference genome (BDG6) using the STAR aligner [19]. Following alignment, the aligned reads were fed into FeatureCounts to extract the gene hit counts [20].

#### 2.9.2 Differential gene expression analysis

All statistical analyses were conducted using R in R Studio version 4.6.1 [21]. DESeq2 was performed using a three-factor model for full analysis of the three variable groups: sex, genotype, and oxygen level. DESeq2’s median-of-ratio size-factor method was applied to account for differences in sequencing depth and RNA composition among the samples [22].

Principal Component Analysis (PCA) was used to visualize sample clustering and analyze variation within experimental groups. Following the PCA plot, further outlier testing was conducted using PCAHubert from the rrcov package [23] to determine potential outliers within the sample. Following PCAHubert outlier assessment, two samples were selectively excluded from further downstream analysis (**Table S1**).

Differential gene expression was performed using the DESeq2 framework. Benjamini-Hochberg procedure was applied to P-values from the differential expression analyses to control for false discovery rate. Differential expression effect sizes were reported as log2fold changes to improve the stability of effect sizes. Genes with an estimated P-value of less than 0.05 and a log2fold change greater than 1 were considered differentially expressed.

Data visualization was conducted in R to illustrate differential gene expression relationships and functional annotations.

Volcano plots were generated using ggplot2 [24], to visualize differential expression results by plotting log2 fold changes against the negative log10 adjusted p-values. Genes established as significant according to the predefined criteria were highlighted to illustrate upregulation and downregulation against nonsignificant genes. The top ten significant genes were labeled with their gene names. A four-panel volcano plot was generated to visualize sex effect across the different genotype and oxygen level conditions.

The DEG overlap Venn diagram [25] was generated to view numerically, shared and unique genes across the different experimental conditions.

Gene Ontology (GO) enrichment analysis was conducted using the R package, clusterProfiler [26], to retrieve functional annotation information about the differentially expressed genes. Gene identifiers were converted to Entrez identifiers using the bitr function, and Gene annotations were retrieved from the *Drosophila melanogaster* annotation database (*or.Dm.eg.db*) [27].

GO enrichment analyses were performed using the enrichGO function. Male and female DEGs were analyzed independently to investigate potential sex differences in functional enrichment. Enrichment analyses were used to identify overrepresented functional annotations.

## 3. Results

### 3.1 Reduced mRNA levels of CG7560 in brain tissue of CG7560 (RNAi) flies

To test whether RNAi and elav-GAL4 did reduced neuronal levels of *CG7560* in brain tissue we measured mRNA levels of *CG7560* (**Figure 2**). We report reduced levels of *CG7560* in *+*w¹¹¹⁸*; UAS-*CG7560*-RNAi/+; elav-GAL4/+* flies when compared to *w^1118^* flies (t(8) = 6, p = 0.05).

**Figure 2.**
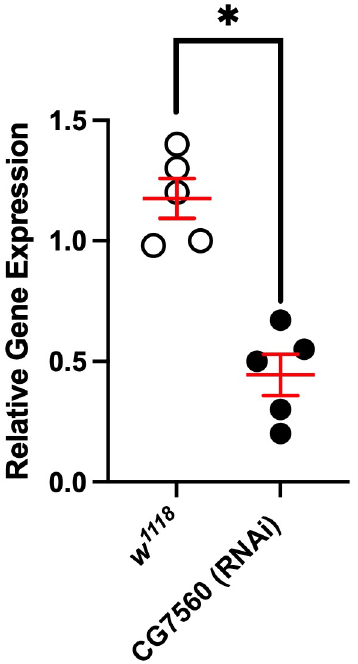
Impact of *CG7560* RNAi with *elav-GAL4* driver on mRNA levels *CG7560* in fly brain tissue. Five different samples from each genotype group were measured. * p = 0.05, un-paried t-test.

### 3.2. Larvae exposed to hypoxia demonstrate increased escape behaviors

To determine whether flies were being exposed to hypoxia, we measured larvae escape behavior over 10 minutes of hypoxia exposure (**Figure 3A**). Vials exposed to hypoxia had more larvae escape food compared to vials at normoxic conditions (F(_3,24_) = 41.55, p = 0.0001. There was difference at 5 and 10 minutes between normoxia and hypoxic groups (p = 0.0001). There was no difference between *CG7560* (RNAi) and *w^1118^* flies (p = 0.46).

**Figure 3.**
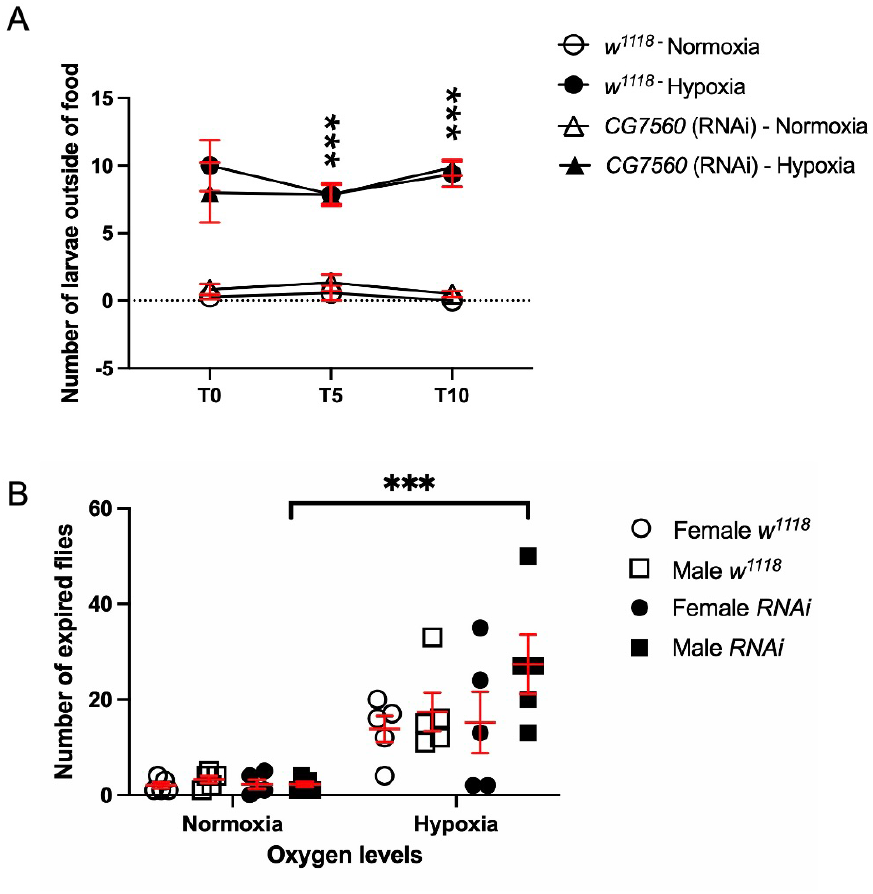
Impact of hypoxia on larvae escape behavior (A) and survival, percentage of expired flies 24 hours (B) of *CG7560* (RNAi) and *w^1118^* flies. ****p < 0.00001, Tukey’s pairwise comparison between indicated groups. The data represent the mean ± standard error of the mean (SEM) of 7 to 9 vials per group.

### 3.3. Mortality increased in all flies exposed to hypoxia and male flies have higher mortality rates

Our previous work has demonstrated that the highest mortality after 24-hours post-hypoxia [12]. In the present study we measured mortality at 24 hours post hypoxia with female and male flies separated.. There was an increase in mortality 24 hours post-hypoxia (**Figure 3B**; F(_1,32_) = 38.99, p = 0.0001). Hypoxic male RNAi flies had the highest levels of mortality compared to normoxia (p = 0.0001). There was no difference between groups in mortality after 24 hours up until 30 days post-hypoxia.

### 3.4. Male RNAi flies have reduced climbing behaviors post-hypoxia

Twenty-four hours and 7 days post-hypoxia, negative geotaxis, climbing behavior, was measured in hypoxic and normoxic male and female flies. We measured total movements and motivation to climb over 20 minutes.

The motivation to climb 24 hours post-hypoxia was reduced in *CG7560* (RNAi) flies (**Figure 4A**). There was a difference between *CG7560* (RNAi) and *w^1118^* flies (F(_1,79_) = 19.63, p = 0.0001) as well as between female and male files (F(_1,79_) = 8.351, p = 0.005). The female and male RNAi flies made less climbs when compared *w^1118^* normoxia flies (p = 0.05). There was no interaction between sex, genotype, and oxygen factors (p = 0.151), genotype and sex (p = 0.47), oxygen and sex (p = 0.89), oxygen levels and genotype (p = 0.14) and oxygen main effect (p = 0.10).

**Figure 4.**
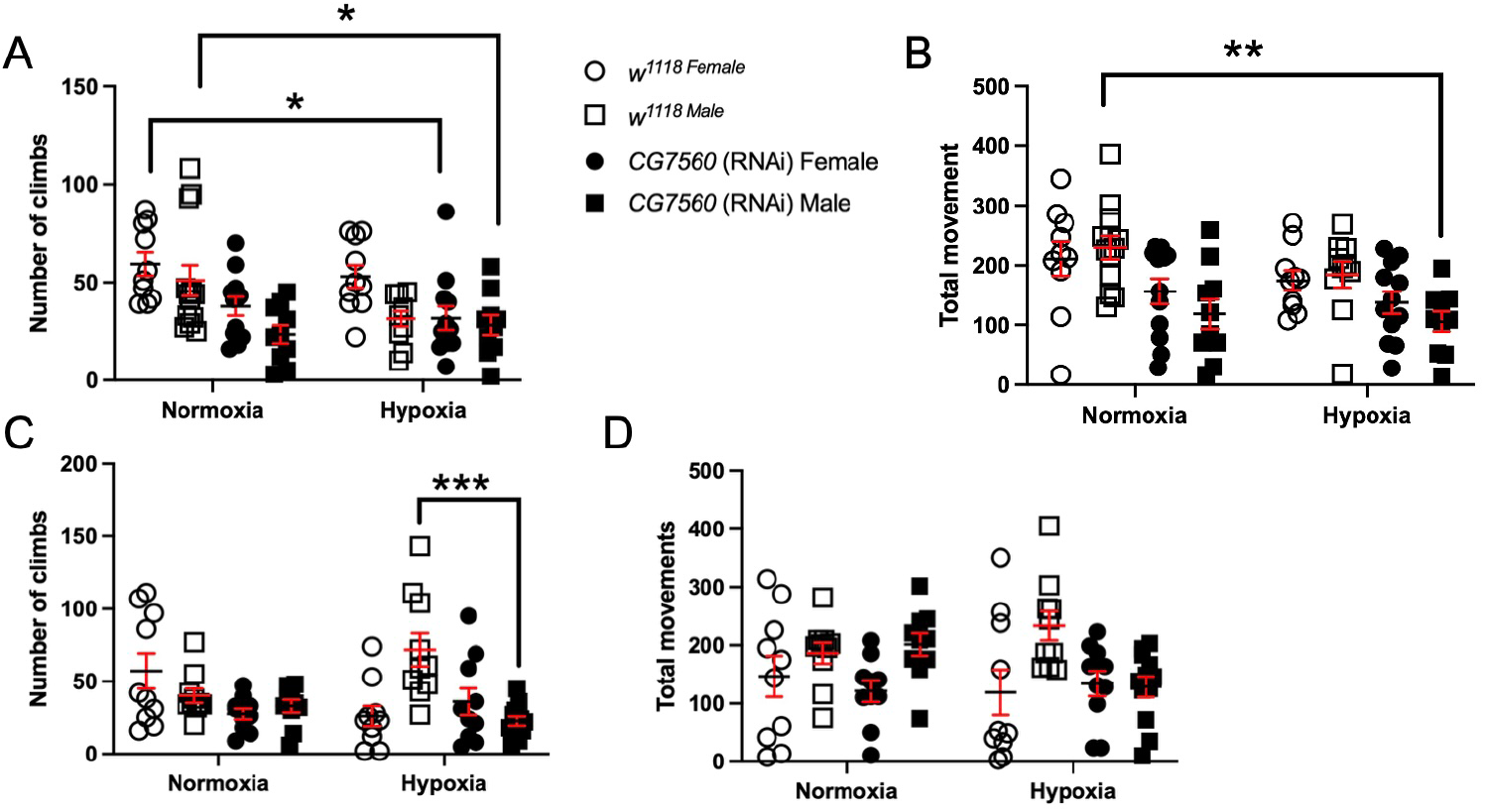
The impact of hypoxia on fly climbing behavior of *CG7560 (*RNAi) and *w^1118^* flies. Twenty-four hours post-hypoxia the motivation to climb (A) and total movements made (B). Seven days post-hypoxia the motivation to climb (C) and total movements made (D). * p < 0.05, **p < 0.001, *** p < 0.001 Tukey’s pairwise comparison. The data represent the mean ± standard error of the mean (SEM) of 10 flies per group.

At the 24-hour post-hypoxia timepoint, the number of movements made by *CG7560* (RNAi) and *w^1118^* flies were different (**Figure 4B**; F (_1,79_) = 21.52, p = 0.0001. Male *CG7560 (*RNAi) flies exposed to hypoxia made less movements compared to *w^1118^* male normoxic flies (p = 0.01). There was no interaction between sex, genotype, and oxygen factors (p = 0.797), genotype and sex (p = 0.11), oxygen and sex (p = 0.98), oxygen and genotype (p = 0.41), oxygen main effect (p = 0.07) and sex effect (p = 0.50).

In a separate group, we measured the motivation to climb at the 7-day post-hypoxia timepoint. We report an interaction between oxygen levels, genotype and sex (**Figure 4C**; F(_1,74_) = 14.38, p = 0.0003) and an interaction between oxygen and sex (F(_1,74_) = 4.170, p = 0.045), as well as a genotype main effect (F(_1,74_) = 12.54, p = 0.0007). Male *CG7560* (RNAi) flies climbed less when compared to *w^1118^* flies (p = 0.001). There was no interaction between genotype and sex (p = 0.09), oxygen levels and genotype (p = 0.91), or oxygen (p = 0.95) or sex (p = 0.33) main effects.

The number of movements was also different between groups (**Figure 4D**). There was an interaction between oxygen, genotype, and sex (F(_1,74_) = 5.038, p = 0.0278) and sex main effect, (F(_1,74_) = 10.28, p=0.0020). There were no differences between groups.

There was no interaction between genotype and sex (p = 0.27), oxygen and sex (p = 0.88), oxygen levels and genotype (p = 0.27), and main effects for oxygen levels (p = 0.58) and genotype (p = 0.17).

### 3.5. Apoptosis reduced in RNAi fly brain tissue 24 hours post-hypoxia

We measured apoptosis using active-caspase 3 in brain tissue 24 hours post hypoxia in female and male flies, representative images of staining from all groups are shown in **Figure 5A**. There was a difference between genotype groups in the volume of active caspase-3 staining (Figure 4B; F(_1,39_) = 4.50, p = 0.04). There was no interaction between sex and geotope (p = 0.92) and sex main effect (p = 0.81). There was no difference between groups for surface area or number of positive cells (p > 0.05). The difference in apoptosis between groups disappeared at the 7 days post-hypoxia time point (p > 0.05).

**Figure 5.**
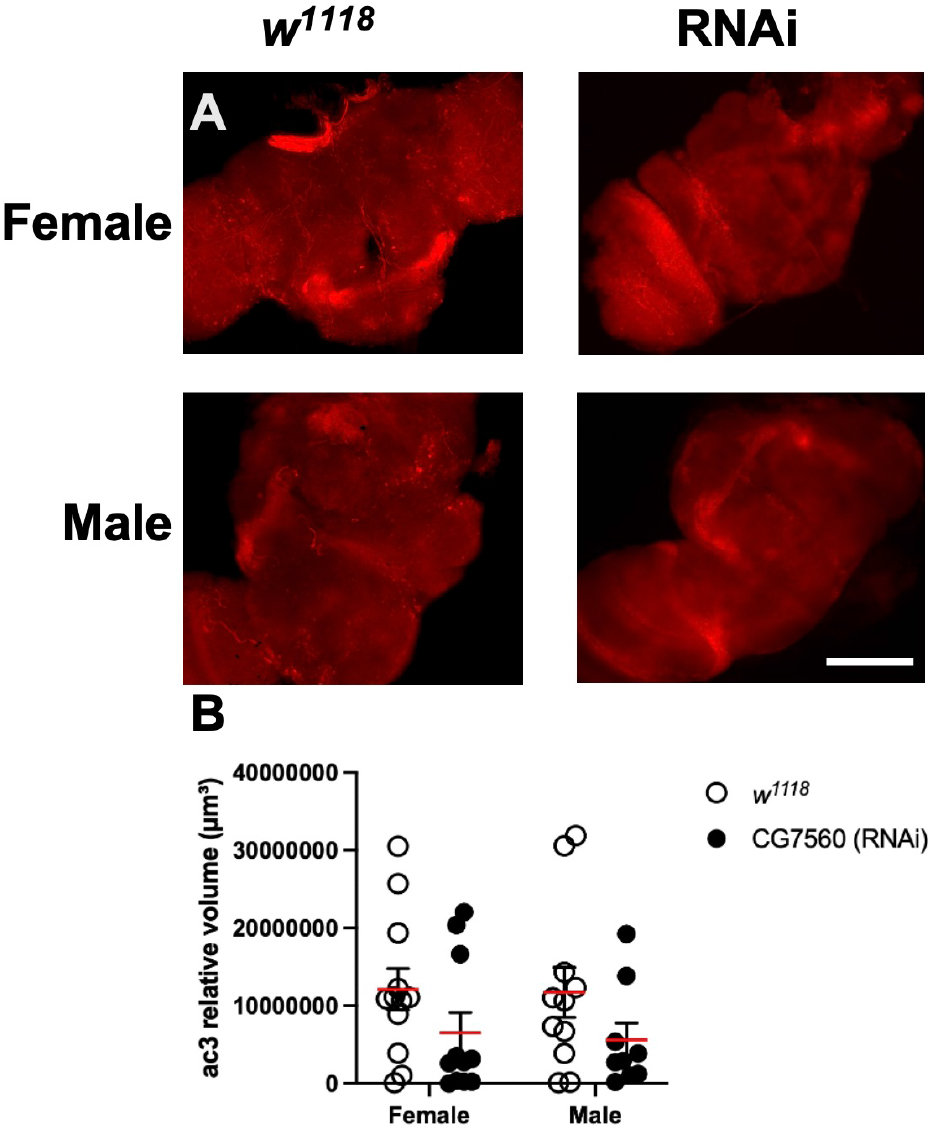
The impact of hypoxia on apoptosis in brain tissue of *CG7560* (RNAi*) and w^1118^* flies. The data represent the mean ± standard error of the mean (SEM) of 7 to 9 files per group.

### 3.6. Phagocytosis increased in female RNAi fly brain tissue 24 hours post-hypoxia

We measured phagocytosis using Draper 5D14 in fly brain tissue. Representative images are shown in **Figure 6A**. We quantified staining using automated analysis of Z-Stacks (**Figure 6B**). There was a difference between female and male flies F(_1,23_) = 7.07, p = 0.014. Female RNAi flies had more positive Draper5D14 cells compared to male RNAi files (p = 0.031). There was a trend for differences of interaction (p = 0.08) and genotype (p = 0.09). The volume or surface area of Draper 5D14 was not different between groups (p > 0.05).

**Figure 6.**
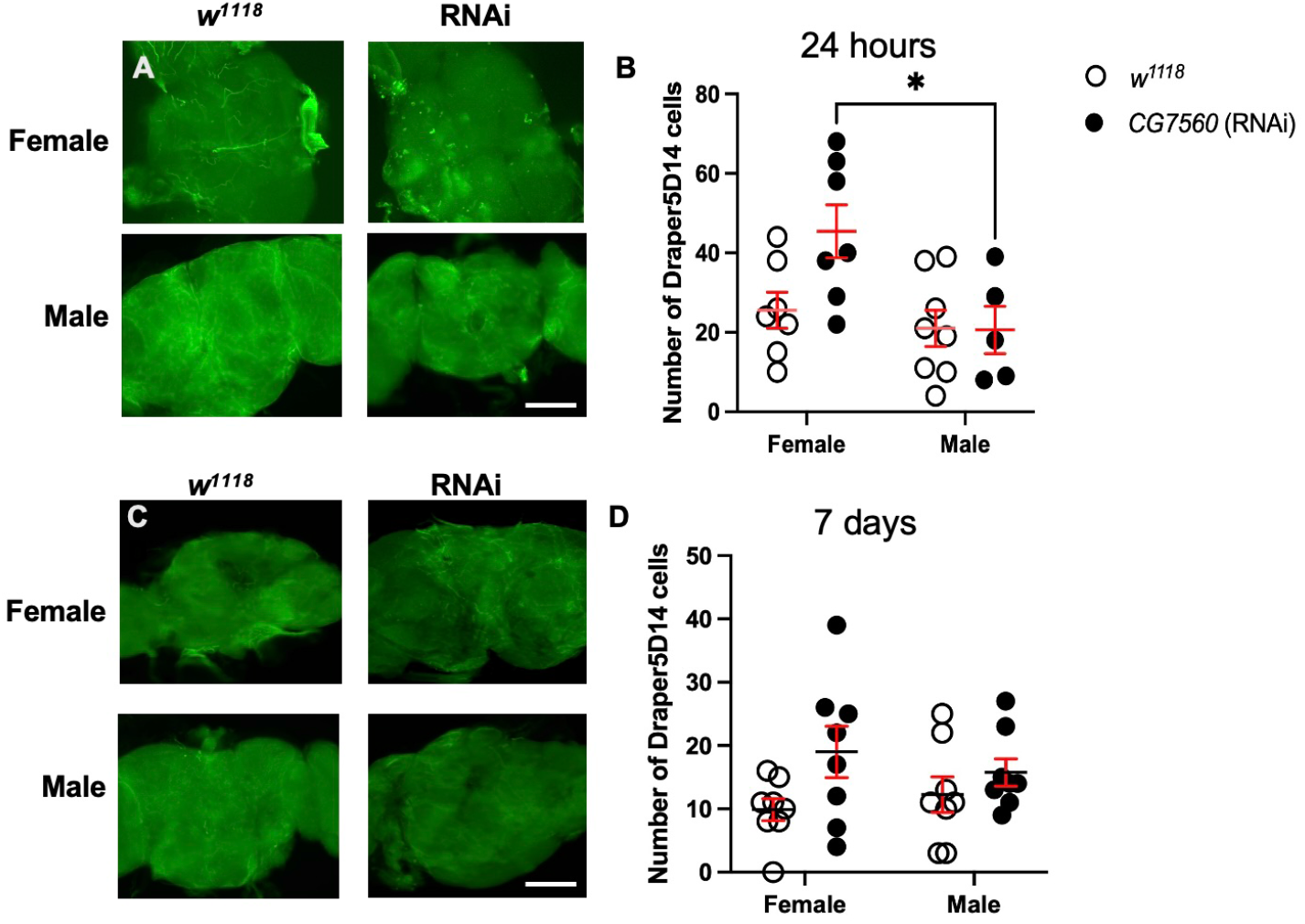
The impact of hypoxia on phagocytosis (Draper 5D14) in brain tissue of *CG7560* (RNAi*) and w^1118^* flies 24-hours (A-B) and 7-days (C-D) post-hypoxia. * p < 0.05, Tukey’s pairwise comparison. The data represent the mean ± standard error of the mean (SEM) of 7 to 8 files per group.

At 7-days post-hypoxia, we observed a difference in the number of cells between *w^1118^* and *CG7560* (RNAi) flies F(_1,28_) = 5.0, p = 0.034 (**Figure 6C** and **6D**). There was no difference between sex (p = 0.88) or interaction (p = 0.33). The volume or surface area of Draper 5D14 was not different between groups (p > 0.05).

### 3.7. RNA Sequence results

Fly head tissue was measured for changes in RNA sequencing at the 24-hour post-hypoxia timepoint. Samples from both female and male were included in analysis.

#### 3.7.1. PCA Plot

A PCA plot was generated for an overall visualization of contextual relationships between the data samples (**Figure 7**). The plot allows for visualization of overall gene expression relations by looking at which differences are the largest. Based on the plot, we inferred that sex was accounting for a substantial component of overall gene expression. The experimental groups, particularly *w^1118^* and *CG7560 (*RNAi), showed accounting for a decent amount of gene expression, while oxygen level appeared to be a much more subdued influence. The positioning of two female RNAi normoxia samples was noted during analysis and led to further investigation of being potential outliers using PCAHubert [23] for statistical support.

**Figure 7.**
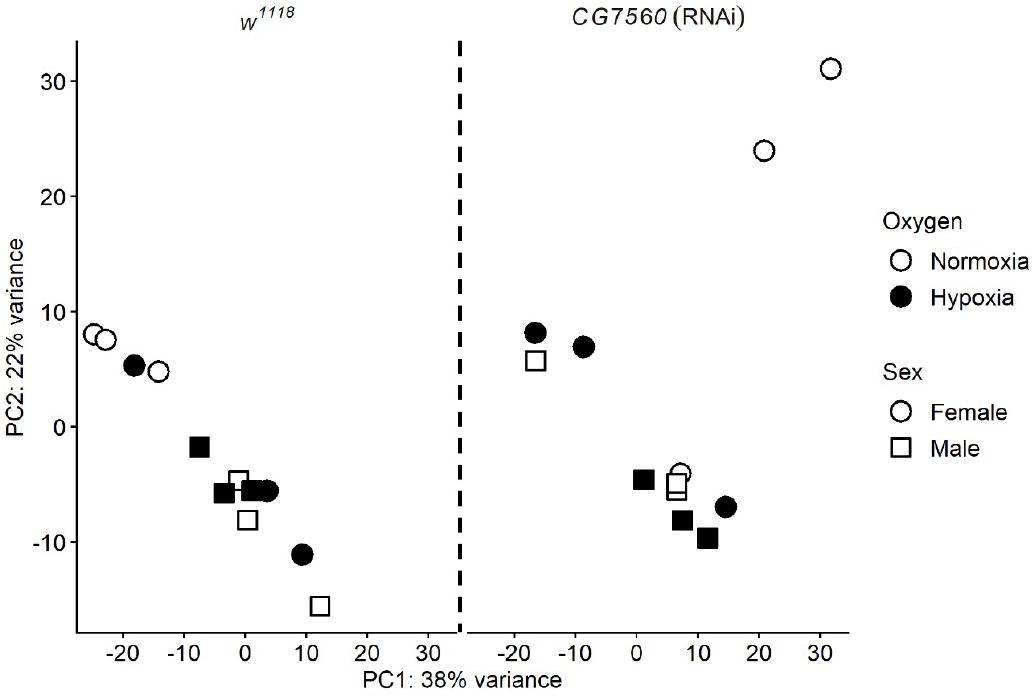
Principal Component Analysis (PCA) of *CG7560* (RNAi) and *w^1118^* flies. Each point represents a biological replicate and is organized by color and shape. Positioning is based on PC1 and PC2 variability.

Robust PCA-based outlier assessment was conducted using PCAHubert. The testing did confirm our female RNAi samples (x7 and x9) as potential multivariate outliers. The samples were excluded from further downstream analysis to prevent varying results from being influenced by the two samples.

#### 3.7.2 Volcano plots identify differentially expressed genes across experimental conditions

Further analysis involved visualizing the differentially expressed genes within our variable groups. We chose to focus on the sex effect within our genotype and oxygen levels. A four-panel volcano plot, highlighting genes differentially expressed within our experimental groups (**Figure 8**). Each panel represented a different genotype and oxygen level combination, allowing for analysis of the sex-specific transcriptional response to be visualized. The comparison between male and female *Drosophila melanogaster* shows a higher number of differentially expressed genes in the normoxia *w^1118^* in comparison to the other groups.

**Figure 8.**
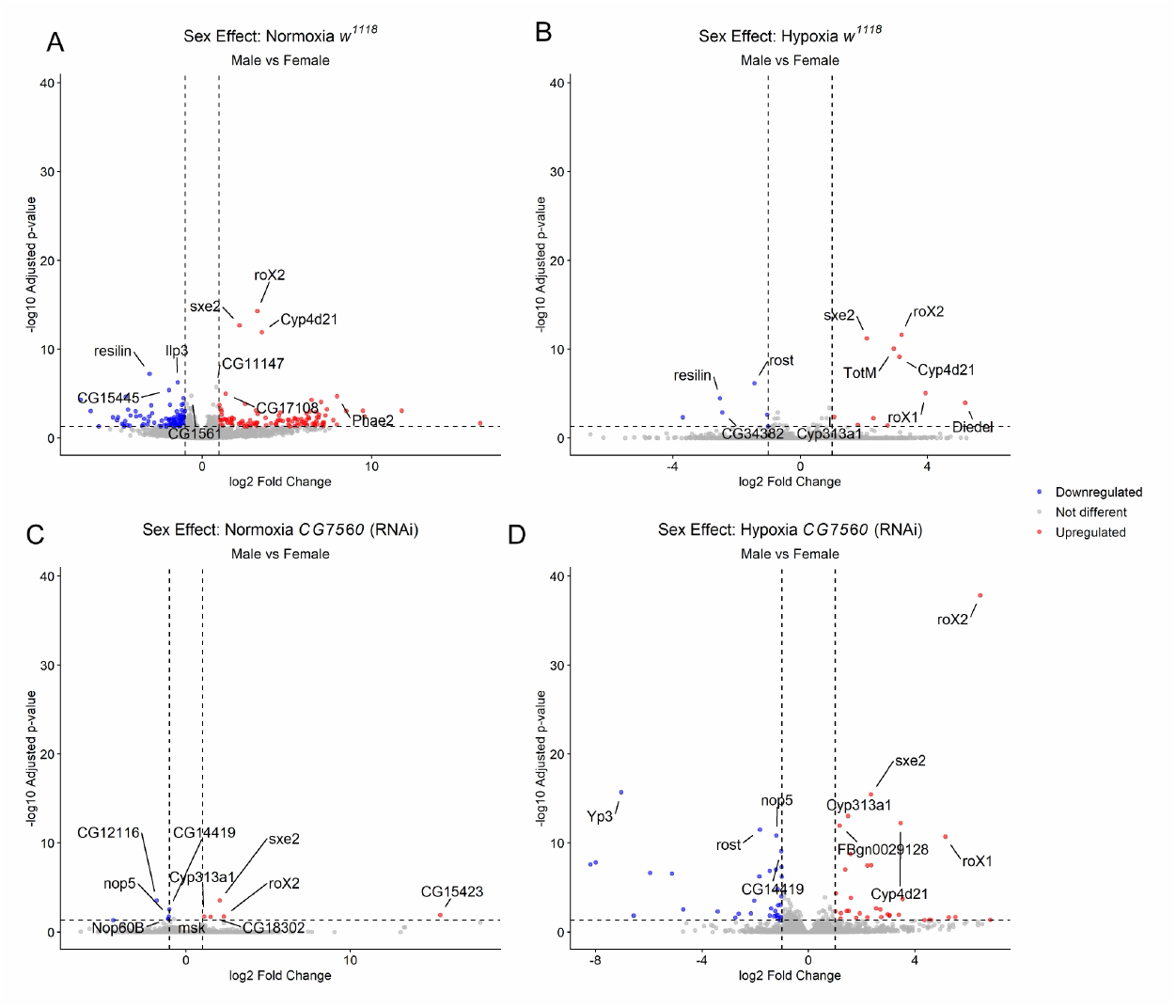
Impact of sex effect in differential gene expression across experimental groups. Volcano plot demonstrates differences in gene expression between male and female flies under normoxic and hypoxic conditions, while also comparing *CG7560* (RNAi*) and w^1118^* flies.

Several genes displayed condition specific patterns across the experimental groups. For example, *sxe2* and *rox2* were consistently upregulated in males across all experimental groups. *Sxe2* is a known protein-encoding gene associated with lipid catabolism, whereas *rox2* is long non-coding RNA on the X2. Furthermore, *resilin* was shown to have an increased expression in female *w^1118^* flies, conversely CG14419 showed increased expression in female *CG7560* (RNAi) flies and is annotated as a salivary glue protein but has yet to be assigned to a particular biological process. On the other hand, the biological process associated with *resilin* is cuticle structure and elasticity. Finally, *rost* is also shown to have in increased in female flies, particularly within the hypoxic groups, and is annotated to be involved in myoblast fusion.

While the volcano plots allowed us to examine differential expression across each individual comparison, we also wanted to understand potential conserved differential gene expression patterns across the different comparisons. To accomplish that, we continued our analysis using a binary matrix to identify upregulated, downregulated, and not significant genes across the different comparisons. This allowed for the identification of shared expression patterns, which we then visualized using heatmaps and GO Enrichment analyses.

#### 3.7.3 Heat maps represent distinct transcriptional patterns

We generated heatmaps using the differentially expressed genes across the female vs. male genotype manipulation (RNAi vs *w^1118^*). Female comparison uses female RNAi flies compared with female *w^1118^* flies, while the male comparison uses expression in male RNAi flies compared with male *w^1118^* flies (**Figure 9A**). The *w^1118^* genotype serves as the reference condition within each sex. Relative expression is shown across the samples, and RNAi condition showing upregulation or downregulation corresponding with the *w^1118^* as the baseline. The sex-specific genotype heatmaps reveal distinct transcriptional patterns across the male and female flies. Comparison between the sex-specific genotype heatmaps shows that transcriptional signatures are not identical between males and females.

**Figure 9.**
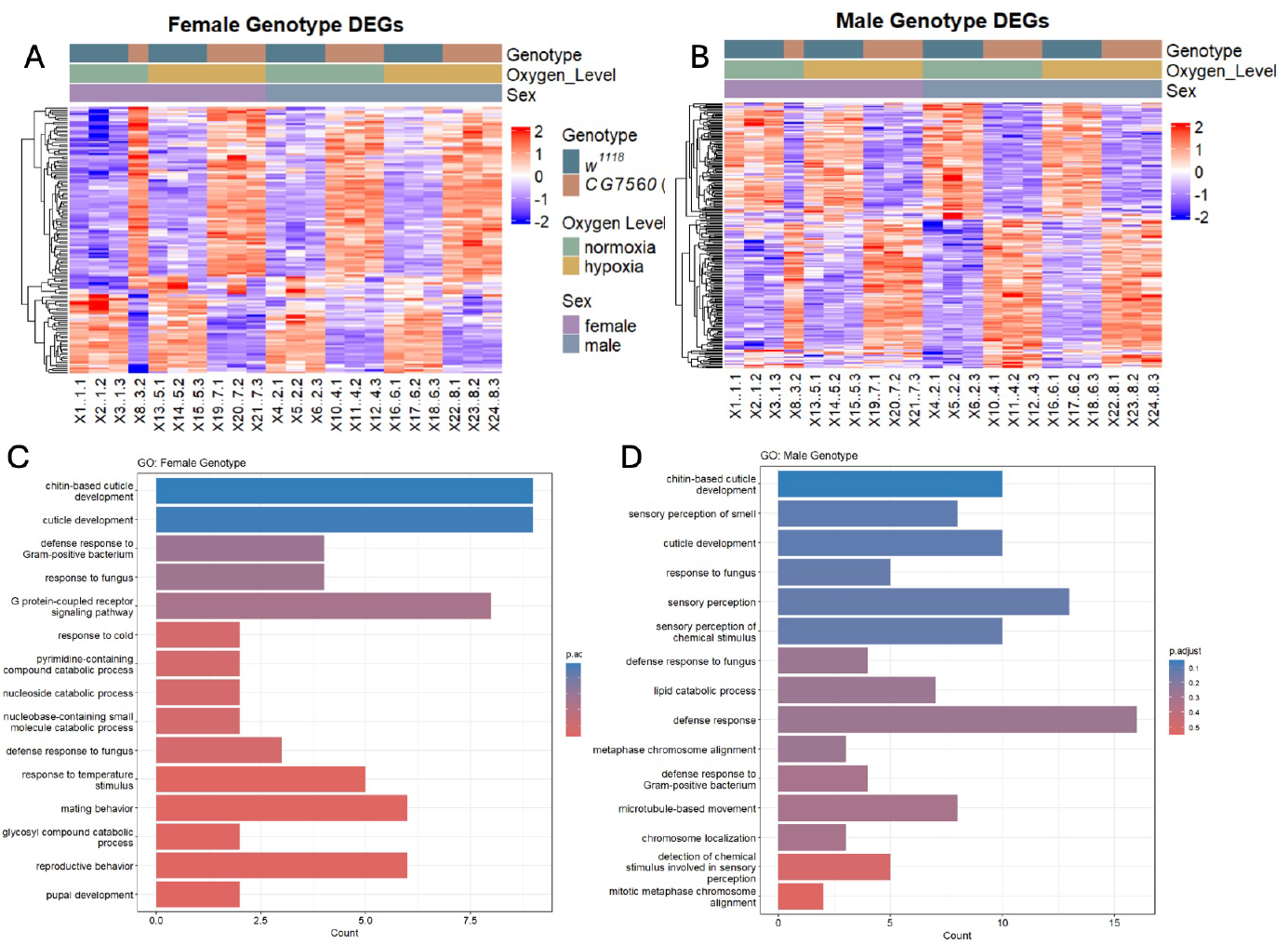
Impact of sex on transcriptomic expression under experimental conditions. Female genotype heatmap (A) visualizes normalized gene expression in female samples comparing *CG7560* (RNAi*) and w^1118^* under hypoxic and normoxic conditions. Male genotype heatmap (B) visualizes normalized gene expression in male samples comparing *CG7560* (RNAi*) and w^1118^* under hypoxic and normoxic conditions. Gene Ontology (GO) enrichment analysis of female-genotype associated differentially expressed genes (C). Gene Ontology (GO) enrichment analysis of male-genotype associated differentially expressed genes (D).

Gene Ontology (GO) enrichment analyses of the previous heatmaps (**Figure 9B**). GO categories associated with cuticle development and chitin-based cuticle development is noted in both female and male genotype comparisons. Response to fungus and defense response to fungus is reported in both males and females. As far as differing results go, it is noted that G protein-coupled receptor signaling pathway is present in the female results and absent in males. Conversely, there are more reported sensory processes noted in males compared to females.

The overlap of genes across each of the experimental factors in the form of a Venn Diagram (**Figure 10**). When looking at oxygen, there are only 10 differentially expressed genes associated with that variable, whereas sex has 187 differentially expressed genes and genotype has 120 differentially expressed genes associated only with those variables. There is some overlap between the sex and oxygen variables, with 18 similar genes differentially expressed. All genes are listed in **Table S2.** Sex and genotype have 4 similar genes, and genotype and oxygen have only 1 similar gene. There are 7 genes differentially expressed within each of the three variable types. Those shared genes are: *Phae2 (Phaedra 2)*, *Jon74E (Jonah 74E), CG15170*, *CG12374*, *CG10910*, *CG6839*, and *CG3819.* Among these genes, *Phae2* and *Jon74E* are annotated with serine protease activity associations, while *CG15170* has been associated with wound healing (FlyBase database)[28].

**Figure 10.**
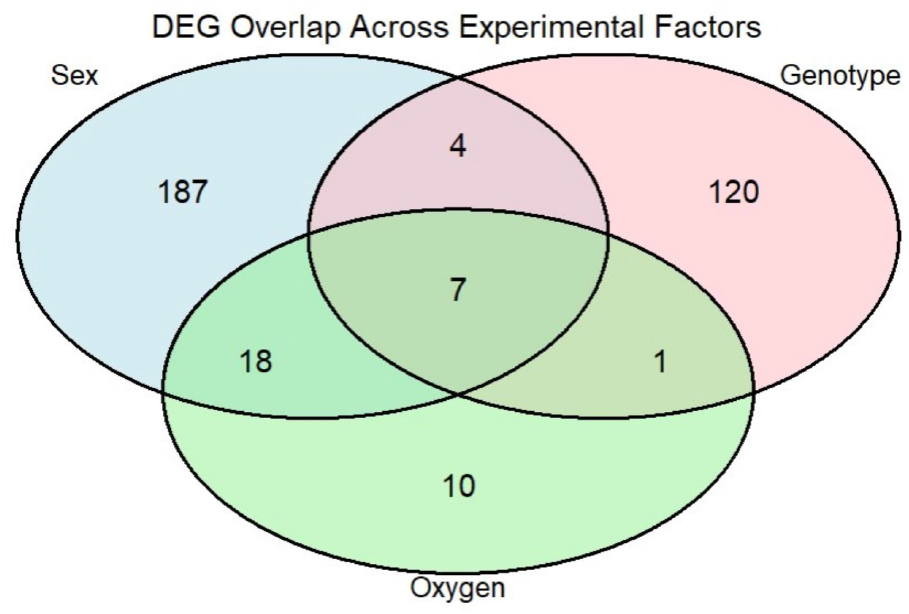
Venn diagram illustrating differentially expressed genes (DEG) across experimental factors.

According to the FlyBase database [28], some of the differentially expressed genes within all three experimental conditions have reported *Homo sapiens* orthologs. For example, *Phae2* is related to members of the *kallikren* (*KLK*) family, while *Jon74E* has orthologs within the *Chymotrpsin-like elastase (CELA)* family. In addition, both *CG6839* and *CG3819* are associated with the *exo/endonuclease G family*, *CG12374* is related to members of the *carboxypepridase A (CPA)* family, and *CG10910* is orthologous to members of the *chloride intracellular channel* (*CLIC)* family.

## 4. Discussion

Hypoxia and nutrition, specifically one-carbon metabolism, regulates health outcomes, are not well defined. In the present study, we investigated the impact of reduced levels of neuronal MTHFR on hypoxic outcomes using the *Drosophila melanogaster* fly model. We report increased mortality in male *CG7560* (RNAi) flies at the 24 hours post-hypoxia timepoint. In terms of the impact of hypoxia on fly climbing behavior, at the 24-hours post-hypoxia timepoint both *CG7560 (*RNAi) female and male RNAi flies had a reduced motivation to fly, this continued to males only at 7-days post-hypoxia. The number of movements made by *CG7560* (RNAi) male flies were also reduced at 24 hours-post-hypoxia timepoint. Interestingly, we report reduced levels of apoptosis at the 24-hour post-hypoxia timepoint, but the difference disappeared at the 7-day post-hypoxia timepoint. We report increased levels of phagocytosis at both the 24-hours and 7-days post-hypoxia timepoint in female *CG7560 (*RNAi) flies. These findings highlight a critical role for one-carbon metabolism in response to hypoxic stress and suggest that MTHFR-mediated pathways influence survival, behavioral recovery, and cellular resilience following hypoxia. These findings underscore the need to analyze male and female flies separately when evaluating post-hypoxic outcomes. Prior studies of hypoxia and anoxia tolerance in *Drosophila melanogaster* have not reported sex-disaggregated outcomes [29–34]; because sex was not examined as a variable, sex-specific effects would not have been detectable in those datasets. These studies, published between 1997 and 2009, predate the growing recognition of sex as a biological variable in preclinical and model organism research [35,36].

The *Drosophila melanogaster* model is resistant to low levels of oxygen, making them attractive to study for hypoxia tolerance [37]. The literature suggests that female fruit flies are more tolerant of hypoxia compared to males this difference may be dependent on genetic background of flies used and experimental conditions [37,38]. It is interesting to note that this is what we also observed in our present study, the male *CG7560* (RNAi) post-hypoxia had higher mortality rates, and their climbing behavior was reduced. There are several physiological differences that may contribute to this sex difference in terms of tolerance to hypoxia. One specific example is the difference in metabolic rate of female versus male flies [37]. Females are reported to have a higher metabolic rate, since they need to produce eggs, develop reproductive tissues, and maintain reproductive function. Male flies have higher mass-corrected oxygen consumption compared to females. It is important to note that metabolic rate is dependent on experimental conditions, other environmental factors, as well as reproductive status of flies. Differences in stress signaling [39], ion regulation [38], and oxidative stress also have been reported to impact outcomes of post-hypoxia [39,40]. In the present study we investigated apoptosis and phagocytosis in brain tissue of flies, as these are two processes well identified to be impacted by hypoxia [41,42].

The onset of hypoxia leads to several cellular processes being activated. In the present study, we focused on phagocytosis and apoptosis. Using active caspase-3 as a marker for apoptosis, we measured total levels in brain tissue and reported a reduction. These results were not expected, as our previous work using an over-supplemented folic acid fly model showed no change in apoptosis [11]. The literature in the fruit fly does not provide a conclusive statement of whether apoptosis is increased post-hypoxia [39,43,44]. The reduction in apoptosis we report in our study may be a result of other brain cell populations that may be adapting to the reduced levels of oxygen [27]. Previous studies using larval *Drosophila melanogaster* have demonstrated cell-type-specific responses to hypoxia within the brain, with neural stem cells exhibiting a more pronounced response than differentiated neurons and glial cells. Although the present study was conducted in adult *Drosophila melanogaster*, these findings provide important context for interpreting our results, as the relatively attenuated hypoxic responses of differentiated neurons and glial cells may reflect differences in oxygen sensitivity and cellular adaptation. However, potential developmental differences between larval and adult brains should be considered when extrapolating these findings.

In the present study we report increased levels of Draper 5D14 in female flies at the 24 hours and 7 days post-hypoxia timepoints. We observed more variation in females at the 7 days post-hypoxia timepoint. Phagocytosis is an essential mechanism for maintaining neuronal homeostasis and facilitating the clearance of damaged cellular material in *Drosophila melanogaster* [41]. Previous work in this area has demonstrated that neuronal injury induces glial activation and upregulation of Draper, the engulfment receptor, which is necessary for the efficient clearance of degenerating axons [46–48]. It should be noted that Draper abundance is not a direct measurement of completed phagocytosis. Higher Draper levels could indicate enhanced glial recruitment to damaged tissue without necessarily demonstrating successful cargo degradation [49]. Hypoxia-induced cellular stress may influence both the production of damaged neuronal material and the capacity of glial cells to recognize, engulf, and degrade cellular debris. Therefore, examining phagocytic responses at multiple time points following hypoxia may provide insight into the contribution of glial clearance mechanisms to neuronal recovery and long-term neurological outcomes. It is interesting that the RNAi female flies have increases levels of Draper, there might increase levels of clearance in these flies.

RNA-seq is a powerful sequencing technique that quantifies RNA and allows insight to transcriptomic information. In our study, the transcriptional differences seen in the normoxia *w^1118^* samples, including a larger number of differentially expressed genes, are potentially related to sex-specific differences rather than from genotype alterations. A previous study, identified several female and male specific genes, gathered from head tissue, demonstrating broad transcriptional differences in the two sexes [50]. Oxygen levels affecting the transcriptome have been previously shown, meaning it could also be an important factor influencing gene expression [51]. Several male specific expression transcripts were identified, two that were noted across all experimental groupings were *Sxe2* (sex-specific enzyme 2) and *Rox2* (RNA on the X2). Studies have previously characterized *Sxe2* as a male specific gene with expression limited to the head, and *Rox2* is a male-specific non-coding RNA related to X –chromosome dosage compensation [52]. The increased expression of these transcripts indicates similar expression patterns previously shown in other studies. In addition, several differentially expressed *Drosophila melanogaster* genes were predicted to have human orthologs. Associated gene families include human kalikrein *(KLK),* chymotrypsin-like elastase *(CELA),* exonuclease G, carboxypeptidase A *(CPA)*, and chloride intracellular channel *(CLIC*)[28]. The conservation of certain gene families indicates potential relevance of biological processes. Orthology does not necessarily mean shared gene function, but it does provide opportunities for further investigation.

Several limitations of the present study should be acknowledged. First, the study was conducted using a single genetic background, which may limit the generalizability of the findings to other *Drosophila melanogaster* strains. Future studies should investigate the effects of hypoxia across different genetic backgrounds to determine whether the observed responses are conserved [43]. Additionally, examining the response to hypoxia in aged flies would provide valuable insight into how aging influences hypoxia tolerance and associated cellular responses in the brain. Finally, investigating reactive oxygen species (ROS) production, cellular stress markers, and metabolic activity [53] would provide a more comprehensive understanding of the molecular and metabolic mechanisms underlying the observed effects of hypoxia. Lastly, we did confirm reduced levels of *CG7560 (RNAi)* flies in brain tissue.

In our future studies we will be including a control RNAi line expressing a hairpin against a sequence absent from the *Drosophila* genome — such as UAS-GFP.RNAi in the matching vector and landing site [10,54]— to control for GAL4-driven hairpin expression and engagement of the endogenous RNAi machinery independently of target knockdown. A landing-site control carrying UAS repeats without a functional hairpin (e.g., VDRC 60101) [55] will additionally control for insertion-site and background effects.

## 5. Conclusions

Our study demonstrates that reducing neuronal levels of the fly equivalent MTHFR impairs health outcomes in both females and males, with sex-specific effects. These findings align with the broader literature showing that genetic deficiencies in one-carbon metabolism compromise brain function and worsen health outcomes especially doing stress, like hypoxic conditions. Further work is needed to define the mechanisms underlying these sex-specific effects and to determine how they relate to one-carbon metabolism in the brain.

## Supplementary Materials

The following supporting information can be downloaded at https://www.mdpi.com/article/doi/s1, Table 1S. Results of PCA Hubert testing for outliers, **Table S2.** Differentially Expressed Genes Across the Different Experimental Conditions, **Table S3:** Differentially Expressed Genes Across the Different Experimental Conditions

## Author Contributions

Conceptualization, N.M.J.; methodology, A.J.A., A.L.I., N.J., K.C., A.J., L.M.B., N.M.J.; validation, N.M.J., formal analysis, A.J.A., A.L.I., N.J., N.M.J.; investigation, A.J.A., A.L.I., N.J., A.J., N.M.J.; resources, L.M.B, N.M.J..; data curation, A.J.A., A.L.I., N.J., K.C., N.M.J..; writing—original draft preparation, A.L.I., N.J., N.M.J.; writing—review and editing, A.J.A., A.L.I., N.J., A.J., L.M.B., N.M.J..; visualization, A.J.A., A.L.I., N.J., N.M.J.; supervision, N.M.J.; project administration, N.M.J.; funding acquisition, N.M.J. All authors have read and agreed to the published version of the manuscript.

## Funding

This work was supported by grants from the American Heart Association (No. 20AIREA35050015) for supplies and United States Department of Agriculture (2025-67018-44947) and National Institutes of Health (1UE5NS144228-01) for salary funds to NMJ.

## Institutional Review Board Statement

Not applicable.

## Informed Consent Statement

Not applicable.

## Data Availability Statement

Data is available on Dryad, DOI: 10.5061/dryad.d51c5b0mb

## Acknowledgments

We want to acknowledge Kristina Buss for her contributions to the RNA sequencing data analysis.

## Conflicts of Interest

The authors declare no conflicts of interest.

## Abbreviations

The following abbreviations are used in this manuscript:

1C: One-carbon metabolism
ESC: Embryonic stem cell
GO: Gene ontology
RNAi: RNA interference
MTHFR: Methyltetrahydrofolate reductase

## Notes

### Competing Interest Statement

The authors have declared no competing interest.

