## Supplemental Tables for "Knockdown of neuronal methylenetetrahydrofolate reductase increases mortality and phagocytosis and impacts climbing behavior and RNA transcription levels after exposure to hypoxia using a *Drosophila melanogaster* model"

**Table 1S.** Results of PCA Hubert testing for outliers.

| Sample Number | Treatment | Sex | Genotype | Distance | Outlier |
| --- | --- | --- | --- | --- | --- |
| 1-1 | Normoxia | Female | $w^{1118}$ | 0.9656127 | No |
| 1-2 | Normoxia | Female | $w^{1118}$ | 1.7805201 | No |
| 1-3 | Normoxia | Female | $w^{1118}$ | 1.6018288 | No |
| 2-1 | Normoxia | Male | $w^{1118}$ | 0.4983858 | No |
| 2-2 | Normoxia | Male | $w^{1118}$ | 2.0530184 | No |
| 2-3 | Normoxia | Male | $w^{1118}$ | 1.3649370 | No |
| 3-1 | Normoxia | Female | *CG7560* (RNAi) | 17.1910641 | Yes |
| 3-2 (8) | Normoxia | Female | *CG7560* (RNAi) | 1.3701082 | No |
| 3-3 (9) | Normoxia | Female | *CG7560* (RNAi) | 12.8698121 | Yes |
| 4-1 (10) | Normoxia | Male | *CG7560* (RNAi) | 0.8969124 | No |
| 4-2 | Normoxia | Male | *CG7560* (RNAi) | 1.0319731 | No |
| 4-3 | Normoxia | Male | *CG7560* (RNAi) | 1.1102921 | No |
| 5-1 | Hypoxia | Female | $w^{1118}$ | 0.4693065 | No |
| 5-2 | Hypoxia | Female | $w^{1118}$ | 1.1785900 | No |
| 5-3 | Hypoxia | Female | $w^{1118}$ | 1.2273319 | No |
| 6-1 | Hypoxia | Male | $w^{1118}$ | 0.4668314 | No |
| 6-2 | Hypoxia | Male | $w^{1118}$ | 1.2509257 | No |
| 6-3 | Hypoxia | Male | $w^{1118}$ | 0.7651439 | No |
| 7-1 | Hypoxia | Female | *CG7560* (RNAi) | 2.0487562 | No |
| 7-2 | Hypoxia | Female | *CG7560* (RNAi) | 1.9992571 | No |
| 7-3 | Hypoxia | Female | *CG7560* (RNAi) | 1.4863230 | No |
| 8-1 | Hypoxia | Male | *CG7560* (RNAi) | 1.0770821 | No |
| 8-2 | Hypoxia | Male | *CG7560* (RNAi) | 0.7625780 | No |
| 8-3 | Hypoxia | Male | *CG7560* (RNAi) | 0.2784204 | No |

**Table S2.** Differentially Expressed Genes Across the Different Experimental Conditions

| | **Oxygen and Genotype** | **Sex and Genotype** | **Sex and Oxygen** | **All three** |
|---|---|---|---|---|
| **Gene Name** | CG4250 | cutlet | Bace | Phae2 |
| | | AttC | Vha100-5 | CG15170 |
| | | CG4962 | Phae1 | CG12374 |
| | | pyd3 | Mal-A1 | CG10910 |
| | | | CNT2 | Jon74E |
| | | | alphaTry | CG6839 |
| | | | betaTry | CG3819 |
| | | | Amy-d | |
| | | | Jon65Aiv | |
| | | | Jon65Aiii | |
| | | | CG18179 | |
| | | | CG13482 | |
| | | | Galphaf | |
| | | | CG7542 | |
| | | | Fst | |
| | | | Pebp1 | |
| | | | CG34026 | |
| | | | CG8952 | |

**Table S3:** Differentially Expressed Genes Across the Different Experimental Conditions

| | **Genotype** | **Oxygen** | **Sex** |
| --- | --- | --- | --- |
| **Gene Name** | Cyp309a2 | TotM | CG4213 |
| | CG17264 | CG13324 | CG5011 |
| | CG15423 | CG4927 | CG42329 |
| | Sirup | CG10062 | CG31955 |
| | CG7778 | GNBP-like3 | CG34176 |
| | Gyc32E | yip7 | Rpn11 |
| | mRpL4 | Hml | Ugt37B1 |
| | CG31808 | Ppn | CG9498 |
| | CG13284 | CG2145 | Sem1 |
| | Tep4 | Cyp6t1 | Nuf2 |
| | CG31683 | | Cyp4d21 |
| | CG40498 | | Tsp29Fb |
| | Yeti | | rost |
| | CG17684 | | borr |
| | CG41378 | | Fbp2 |
| | dpr21 | | CG33301 |
| | CG34215 | | Usp14 |
| | Tsp42En | | CG7384 |
| | Cyp9b1 | | CG17108 |
| | Cyp6a14 | | Lip2 |
| | FANCI | | Crys |
| | Cyp4p2 | | Ube4B |
| | Cyp4p1 | | Vajk1 |
| | sprt | | CG31775 |
| | CG18343 | | CG42586 |
| | Cpr49Ag | | CG42876 |
| | CG30050 | | CG31821 |
| | vis | | Prosbeta4 |
| | CG30054 | | Rpn3 |
| | GLS | | CG17544 |
| | Obp49a | | AANATL3 |
| | CG8768 | | CG12825 |
| | Cyp9h1 | | Mal-A2 |
| | Cyp6a17 | | Mal-A6 |
| | CG5773 | | Mal-A7 |
| | BomBc1 | | Mal-A8 |
| | BomS4 | | Prosalpha7 |
| | BomS5 | | kappaTry |
| | GstE1 | | epsilonTry |
| | GstE5 | | Cpr49Ac |
| | CG15080 | | CG8834 |
| | Obp56h | | Taz |
| | Ipk1 | | CG13325 |
| | GM130 | | TppII |

| | | | |
|---|---|---|---|
| | CG42260 | | Rpn13 |
| | SIFa | | Mdr50 |
| | Cpr60D | | Rpn6 |
| | mthl8 | | NA |
| | hng3 | | CG12963 |
| | LysC | | Asph |
| | LysD | | resilin |
| | CG33965 | | Amy-p |
| | CNMa | | CG6484 |
| | lncRNA:CR45426 | | CG10911 |
| | Cyp4d20 | | CG10912 |
| | Drsl4 | | GstE8 |
| | Drsl5 | | GstE9 |
| | CG10357 | | edl |
| | asRNA:CR45822 | | Jheh3 |
| | CG8539 | | DptB |
| | mmm | | tn |
| | Hsp67Bc | | Obp56e |
| | CG3088 | | CG8654 |
| | Dph1 | | Cpr56F |
| | CG11529 | | Fem-1 |
| | comm3 | | CG13492 |
| | aos | | CG34040 |
| | Rh4 | | CG4363 |
| | Ir75b | | CG4377 |
| | CG32195 | | CG9825 |
| | AstC-R1 | | CG9380 |
| | HipHop | | Kah |
| | hpRNA:CR32207 | | LysB |
| | hpRNA:CR33940 | | LysE |
| | Cyp305a1 | | Psa |
| | TwdlG | | ACXD |
| | lncRNA:CR44922 | | CG16758 |
| | spartin | | Cpr64Aa |
| | CG2604 | | CG33514 |
| | Ccp84Aa | | Alp10 |
| | Gld | | Txl |
| | CG6465 | | Or65b |
| | lncRNA:CR45577 | | exex |
| | CG14715 | | CG18180 |
| | CG3397 | | Ilp3 |
| | CG5961 | | CG34382 |
| | Adgf-C | | Srg2 |
| | CG6912 | | Fbp1 |
| | asRNA:CR45600 | | CG3868 |
| | CG6654 | | Prosbeta2 |

https://doi.org/10.3390/xxxxx

| | | | |
|---|---|---|---|
| | CG31446 | | CG13067 |
| | js | | CG13062 |
| | Ada2a | | Rpn12 |
| | CG34377 | | PGRP-SB1 |
| | rdhB | | nudC |
| | CG7054 | | Eip74EF |
| | to | | Rpn10 |
| | CG3348 | | CG14565 |
| | Dhc98D | | Chs2 |
| | CG11841 | | Rpn5 |
| | Obp99d | | Obp83cd |
| | CG7601 | | alpha-Est2 |
| | Acf | | CG3223 |
| | lncRNA:CR40469 | | CG9626 |
| | CG3699 | | Whamy |
| | Mur2B | | CG6830 |
| | NAAT1 | | CG17404 |
| | CG3097 | | GstD10 |
| | Shmt | | GstD9 |
| | CR32745 | | CG8483 |
| | CG32726 | | Set8 |
| | cyr | | AOX1 |
| | CG9689 | | sxe2 |
| | CG4004 | | CG45045 |
| | CG5162 | | CG12321 |
| | CG8661 | | CG6231 |
| | lncRNA:CR32553 | | CG31189 |
| | CG12655 | | CG17298 |
| | Dop2R | | fit |
| | Mgstl | | CG6028 |
| | | | Rpn7 |
| | | | CG34375 |
| | | | CG13833 |
| | | | CG17109 |
| | | | Rpn9 |
| | | | Rpt5 |
| | | | Npc2f |
| | | | mora |
| | | | CG11878 |
| | | | CG31300 |
| | | | CG31104 |
| | | | CG31288 |
| | | | CG5107 |
| | | | CG6295 |
| | | | Rpn2 |
| | | | rdog |

| | | | |
|---|---|---|---|
| | | | CG7567 |
| | | | Jon99Cii |
| | | | Jon99Ci |
| | | | CecA1 |
| | | | CecA2 |
| | | | CecB |
| | | | CecC |
| | | | PH4alphaNE1 |
| | | | tmod |
| | | | arg |
| | | | vnd |
| | | | CG5254 |
| | | | tw |
| | | | CG11380 |
| | | | CG14770 |
| | | | b6 |
| | | | Cyp4d14 |
| | | | Mct1 |
| | | | asRNA:CR43637 |
| | | | brv3 |
| | | | lncRNA:roX1 |
| | | | frma |
| | | | Rpt4 |
| | | | CG1440 |
| | | | CG15347 |
| | | | CG32706 |
| | | | SmydA-9 |
| | | | CG17754 |
| | | | Ypel |
| | | | CG12643 |
| | | | Rpt3 |
| | | | Lint-1 |
| | | | lncRNA:roX2 |
| | | | nod |
| | | | Sclp |
| | | | Lsp1alpha |
| | | | CG42237 |
| | | | Yp3 |
| | | | CG5321 |
| | | | fiz |
| | | | Prosalpha4 |
| | | | CG9903 |
| | | | CG13005 |
| | | | CG12995 |
| | | | CG42323 |
| | | | Diedel3 |

| | | | |
|---|---|---|---|
| | | | CG33939 |
| | | | CG14195 |
| | | | CG15445 |
| | | | Rpt6 |
| | | | FucTC |

https://doi.org/10.3390/xxxxx
